# Face perception develops in parallel for male and female faces during early infancy: A longitudinal frequency-tagging electroencephalographic study

**DOI:** 10.64898/2026.12.23.776334

**Authors:** D. Rekow, D. H. Bayir, B. Roeder

## Abstract

While behavioral studies consensually describe a female face bias in infancy, the neural underpinnings of this visual processing advantage remain understudied. The present study investigated in (mainly White) infants the development of the neural face-selective responses according to face-sex using frequency-tagging electroencephalography along with individual face exposure report. Face-selective responses to women and men’s faces viewed among nonface stimuli were extracted and compared in amplitude and significance. Across a main longitudinal sample (N = 30, 17 females) tested at 2 and 5 months, and two independent cross-sectional samples (2 months: N = 29, 12 females; 5 months: N = 32, 16 females) added to the longitudinal group (N = 91 infants in total), analyses consistently revealed that the face responses were stronger at 5 than 2 months (F > 7, BF_01_ < 0.3), despite no effect of face-sex (F < 0.1, BF_01_ > 8). Face exposure reports demonstrated a commonly observed higher prevalence of female face exposure in infant’s daily experience, which however did not correlate to their neural face responses. Altogether, the present findings suggest that the neural visual response to each face-sex develops in parallel in early infancy and do not explain the previously reported behavioral asymmetries.

**Lay Summary:** Infants demonstrate a visual preference for female faces, yet it remains unclear whether this preference reflects differences in how their brains respond to faces of different sexes. We measured infant’s neural activity at age two and five months in response to faces of women, men, and other objects. Parents completed a questionnaire documenting how often infants encountered female and male faces in their everyday lives. Neural responses to faces improved between two and five months, but did not differ between the sex of faces at either age. Although infants were more exposed to female individuals, this exposure asymmetry remained independent of their brain responses. These findings suggest that neural responses to faces develop similarly for female and male faces.

## Introduction

Visually categorizing the world, that is, providing a similar response to items based on a grouping of shared traits, and a dissimilar one to other items lacking of these traits, is of fundamental importance for any living being (Smith et al., 2016). In humans, social categories (in particular: gender, age and race (Kinzler et al., 2010)) are prominent and emerge early enough to shape behaviors by 3 years of age (Shutts et al., 2010). Notably, evidence accumulated for over 4 decades suggested that young infants already display markedly differentiated behavior towards male vs. female attributes (Fagan, 1972, 1976; Fagan & Singer, 1979). However, to date, the underlying neural mechanisms accompanying the perception of sex-related cues remain largely under investigated in infancy.

Consistent with this early sensitivity to sex-related information, previous studies have reported that infants’ gaze-following behavior differs depending on whether the cue is provided by a man or woman (Pickron et al., 2017). At 4 months, infants showed stronger activation of the frontal cortex to female voices (Sulpizio et al., 2018), consistent with evidence that infants discriminate voices by sex from birth (K. Johnson et al., 2014; Jusczyl et al., 1992; Miller, 1983; Miller et al., 1982). Similarly, infant’s visual scanning patterns differed between male and female bodies (White et al., 2018, 2019), and faces (Gredebäck et al., 2012). The availability of sex-related information in faces is associated with sexual dimorphism in facial morphology (Roberts & Bruce, 1988). In infants, studies have highlighted that smiling (Bayet et al., 2015) and hairline (Hillairet de Boisferon et al., 2014), but not skin color (Kim et al., 2015), contributed to face-sex perception. The early emergence of this visual sensitivity actually raises questions about its origins. In a study on nonhuman primates reared without exposure to faces, infant rhesus macaques looked differently at the female vs. male macaque faces, suggesting that they discriminated them. Importantly, this differential looking did not generalize to human faces, pointing that face-sex sensitivity may nonetheless rely on visual experience (Paukner et al., 2010). Together, these findings indicate that sex-related information is perceptually available early in development and can constitute a salient dimension of infants’ visual and social environment.

Studies have converged on the observation that infant behavioral visual responses to female and male faces are not equivalent (Marquis & Sugden, 2019; Quinn et al., 2019; Ramsey et al., 2005). From 3 months of age: infants display a spontaneous female face preference over male faces (Hillairet de Boisferon et al., 2014; Kim et al., 2015; Liu et al., 2015; Quinn et al., 2002, 2008; Tham et al., 2015; S. P. Johnson et al., 2021; Sugden & Marquis, 2017; see Quinn et al., 2019 for a review, 2010). Furthermore, studies investigating category formation showed that infants could more easily form categories of female than of male faces (Leinbach & Fagot, 1993; Quinn et al., 2002; Waxman & Grace, 2012). However, this was found less consistent (S. P. Johnson et al., 2021; Leinbach & Fagot, 1993; Waxman & Grace, 2012; Younger & Fearing, 1999), possibly because of an interference from the female face preference (Quinn et al., 2019; Ramsey et al., 2005). In sum, female and male faces elicit discriminative visual behaviors during early development.

As a consequence, infants have displayed a more elaborate female face representation. The advantage for female faces translates into prototype formation, as newborn, 3- and 6-month-old infants formed female face prototypes (de Haan et al., 2001; Rubenstein et al., 1999; Walton & Bower, 1993) whereas 6 or 8 month-old infants failed with male faces (Ramsey et al., 2005). In studies using different-race faces, the female face preference was found mainly for own-race faces (Damon et al., 2023; Kim et al., 2015; Liu et al., 2015; Quinn et al., 2008; Waxman & Grace, 2012), and only older infants recognized own-race male faces (Waxman & Grace, 2012). Regarding identity discrimination, at birth (Bushnell et al., 1989; Field et al., 1984; Pascalis et al., 1995; Turati et al., 2006) and after a few months (de Haan & Nelson, 1997; Sangrigoli & de Schonen, 2004), infants displayed a discriminative behavior between their mother’s face and that of a stranger female. Strikingly, no father’s or male face discrimination was observed in newborns (Walton et al., 1992) or 7 month-old infants (Fagan, 1976). Finally, in case of audiovisual coherence, where infants were expected to match the genders of faces and voices, infant matched female pairs from 6 months old (Hillairet De Boisferon et al., 2015; Patterson & Werker, 2002; Poulin-Dubois et al., 1994; Richoz et al., 2017; Walker-Andrews et al., 1991), but male pairs only from 18 months of age (Poulin-Dubois et al., 1998).

In sum, the behavioral literature has established a robust asymmetry in infants’ responses to female and male faces. Yet, the neural mechanisms through which these asymmetries emerge, and how they develop over infancy remain poorly understood. This gap is particularly notable given the scarcity of studies directly examining neural responses as a function of face-sex. Most often, the sex of face stimuli is overlooked as an experimental factor: either both female and male faces are included without testing for face-sex differences (e.g., Di Lorenzo et al., 2020), the sex of face stimuli is omitted (e.g., Scott et al., 2006), or only female faces are used (e.g. Conte et al., 2020). Actually, infant studies have preferably used female face stimuli for generic face-specific activity (Conte et al., 2020; Halit et al., 2003), facial expression perception (Leppänen et al., 2007; Poncet et al., 2022; Xie et al., 2019), or identity recognition, mostly using the mother’s face as *the* familiar face (de Haan & Nelson, 1997; Mash et al., 2013; Nakato et al., 2011; Rigato et al., 2025), possibly because of the female bias. Consequently, the existing literature, accumulated over the last four decades, provides very little information about the neural correlates of face-sex in infancy. To the best of our knowledge, incidental face-sex effects have been reported in two event-related potentials studies: In an identity repetition paradigm, 9-month-old infants showed a late positivity effect for novel male, but not female, identities (Peykarjou et al., 2016). More recently, paternal odor was found to modulate emotional face processing in 7-month-old infants specifically for male faces (Düfeld & Jessen, 2026). To the best of our knowledge, only one study has directly tackled infant’s neural activity in response to face-sex (Righi et al., 2014) and found enhancement of the N290 for novel female faces only. The authors inferred a greater individuation of female faces, associated with greater experience with female caregivers. Thus, although this isolated finding provides preliminary evidence for differential neural processing of female and male faces, it remains unclear which neural processes distinguish responses to female and male faces in infancy and whether these processes change over development.

Experience constitutes a particularly plausible account of these perceptual asymmetries. Indeed, several of the behavioral findings reviewed above suggest that infants’ differential experience with female and male faces may shape their responses to these categories. Infants primarily reared by a male caregiver were found to present a male face preference at 4 months (Quinn et al., 2002), and reduced asymmetries in processing male and female faces from 10 months of age (Juvrud et al., 2019; Rennels et al., 2017). One might therefore expect the accumulation of experience with male faces to progressively reduce the female-face preference and support refined processing of male faces with age. Yet empirical findings remain unconvincing, with studies reporting a decline in female-face preference from around 10 months of age (Liu et al., 2015; Tham et al., 2015; Younger & Fearing, 1999) and others not reporting any (S. P. Johnson et al., 2021; Leinbach & Fagot, 1993). Concluding on this inconsistency, Marquis and Sugden’s (2019) meta-analysis found no overall effect of age on infant face-sex perception. They proposed that the exposure to male faces is only exceptionally null which may limit the emergence of clear developmental effects. Moreover, infants may acquire experience with male faces during laboratory testing, potentially interfering with the measures (Ramsey et al., 2005). Taken together, these findings suggest that differential experience with female and male faces is a plausible contributor to face-sex asymmetries, but its development remain difficult to predict due to mixed exposure. Individual differences in infants’ experience may play an important role and may obscure developmental trajectories at the group level.

Measuring infants’ natural face environment is therefore essential to better understand the role of experience in the development of face processing. Two complementary approaches have been developed to document infants’ everyday “face diet”. Head-mounted cameras worn outside the laboratory have provided ecological samples of infants’ viewpoints from 1 month to 2 years of age (Fausey et al., 2016; Jayaraman et al., 2015, 2017; Jayaraman & Smith, 2019; Sugden et al., 2014; Sugden & Moulson, 2019). Else, at-home parent-reported questionnaires have been designed to precisely investigate infants’ interactions with caregivers, other familiar individuals, and exposure to strangers over a full week (Rennels & Davis, 2008). Combining precise “face diet” measures with laboratory investigations of neural face processing would be particularly informative here. However, combining these approaches would be quite demanding to both the families and experimenters. There is therefore a need for a feasible measure of precise individual face exposure that can be integrated into laboratory-based developmental studies.

In sum, infants show marked asymmetries in their responses to female and male faces, which appear to be shaped, at least in part, by their visual experience. However, little is known about the neural mechanisms underlying these asymmetries and possible neural changes as the infant grow older. The present study therefore investigated whether neural responses to faces differ according to face-sex during early infancy, and whether individual differences in everyday exposure to face-sex are related to these neural responses. To address these questions, we collected face-selective EEG responses in a longitudinal sample of infants tested at approximately 2 and 5 months of age, complemented by corresponding independent cross-sectional samples. These ages were selected because the preference for female faces is already well established and consensual from the age of 3 months. We used a frequency-tagging EEG (FT-EEG) approach, displaying streams of nonface stimuli (at 6 Hz) among which faces were periodically presented (at 1 Hz), which allowed visual neural responses to be measured at their predefined frequencies. Importantly, faces of men and women were embedded within the same stimulation sequences in a randomized order, enabling neural responses to each face-sex to be separated offline while minimizing sex-related fluctuations in visual attention. In addition, the stimuli had previously been validated for measuring face-selective responses from 2 months of age (Rekow et al., 2026) and were recently used in adults to investigate face-gender judgments and neural responses to face-sex (Rekow & Röder, 2026), yielding a distinct face-sex effect. This design therefore allowed us to examine face responses not only according to sex, but also to their degree of sex distinctiveness. Finally, we adapted the questionnaires developed by Rennels and Davis (2008) for an in-laboratory assessment based on infants’ recent average face experience.

We first examined whether women and men’s faces separately elicited significant face-selective responses, defined as responses above zero at the predefined face frequency, and whether these response amplitudes differed between women and men’s faces (H1). We then investigated whether the amplitude of these responses increased between 2 and 5 months of age (H2), and whether this difference varied with face-sex (H3). In addition, we examined whether individual differences in infants’ everyday exposure to faces of men or women were associated with their corresponding neural responses (H4). Finally, we expected that (amplitude and significance) responses at the general stimulation frequency (6 Hz) would remain independent of age and face-sex (H5). Because the direction and magnitude of several predicted effects remained difficult to establish from the existing literature, frequentist analyses were complemented by Bayesian analyses to quantify the evidence for the respective hypotheses.

## Material and Methods

### Participants Recruitment and Sample Size

Between November 2023 and July 2026, a total of 94 infant participants were recruited, at age 2 and 5 months. Of them, N = 30 participants came at both age (Longitudinal sample, 17 females), and 64 infants contributed to a single session, either at 2 or 5 months of age. In total, a subsample of 49 infants had taken part in a prior study (Rekow et al., 2026) which presented the same paradigm and stimuli: 17 aged 2 months (9 Longitudinal), and 32 aged 5 months (3 Longitudinal). Of the longitudinal sample, no data were excluded, whereas N = 3 2-month-old infants were excluded from the single-session sample due to a lack of usable data after cleaning and preprocessing the signal (see below). The final sample thus included N = 91 infants (N = 121 datasets, see Table 1 for details of sex and age). The main analyses were conducted on the Longitudinal sample.

**Table 1.** Participant information across the longitudinal, single-session and full samples.

|  | ***Main analyses*** |  | ***Complementary analyses*** |  |  |  |
|  | ***Longitudinal*** |  | ***Single-session*** |  | ***Full sample*** |  |
|  | ***2 months*** | ***5 months*** | ***2 months*** | ***5 months*** | ***2 months*** | ***5 months*** |
|---|---|---|---|---|---|---|
| ***Included*** |  |  |  |  |  |  |
| N | 30 |  | 29 | 32 | 59 | 62 |
| N female | 17 |  | 12 | 16 | 29 | 33 |
| ***Age (days)*** |  |  |  |  |  |  |
| mean | 74.87 | 152.47 | 73.17 | 156.47 | 74.03 | 154.53 |
| SD | 12.05 | 9.99 | 11.17 | 13.05 | 11.55 | 11.75 |
| range | 55–97 | 130–179 | 58–100 | 138–200 | 55–100 | 130–200 |
| ***SES (N)*** |  |  |  |  |  |  |
| high | 10 (33.3%) |  | 21 (72.4%) | 21 (65.6%) | 31 (52.5%) | 31 (50%) |
| medium | 17 (56.7%) |  | 8 (27.6%) | 11 (34.4%) | 25 (42.4%) | 28 (45.2%) |
| low | 3 (10%) |  | 0 | 0 | 3 (5.1%) | 3 (4.8%) |
| ***Language*** |  |  |  |  |  |  |
| monolingual | 17 (56.7%) |  | 18 (62.1%) | 9 (28.1%) | 35 (59.3 %) | 26 (41.9%) |
| bilingual | 13 (43.3%) |  | 11 (37.9%) | 23 (71.9%) | 24 (40.7%) | 36 (58.1%) |

Parents reported their infant to be born healthy, at term, and having no knowledge of neurological or sensory issue. Written inform consent was obtained from a legal guardian prior to testing. Testing followed the ethical guidelines presented in the Declaration of Helsinki and had been approved by the local ethical board of [blind for review].

The sample size estimation for the present study was calculated to ensure the testability of hypothesis 1, in particular, the measure of face response significance (t-test > 0, one-tailed) separately to faces of men or women in 2-5 month-old infants of the Longitudinal sample. Due to the sample overlap between the present study and the study from Rekow et al. (2026), we defined an a priori sample size for our longitudinal sample based on another face categorization publication in 4-month-old infants (Kiseleva et al., 2024) from their open-source data. The effect size was obtained from a one-sample t-test against zero, t(20) = 2.88, resulting in Cohen’s d = 0.63 (data corresponding to “G1” datasets, for the face categorization at 1 Hz over all electrodes analyzed in the reference article). Using GPower 3.1.9.7 (Faul et al., 2007), we conducted an a priori power analysis with a two-tailed test, α = 0.05, and statistical power of 0.95, the “difference from constant (one sample case)” procedure indicated a minimal required sample size of 29 infants.

### Sociodemographic Information

The families were in large majority of White descent and living in a German large urban area ([city blind for review]). All detailed sociodemographic background obtained from questionnaire is summarized in Table 1. We assessed each family’s sociodemographic status (SES) based on occupational status, classified according to the International Standard Classification of Occupations 2008 (*International Standard Classification of Occupations 2008 (ISCO-08)*, 2012) from at least 1 parent’s occupation. Language was qualified as “monolingual” if only German was the mother-tongue used in the household, or “bilingual” if another language was also used.

### Face Exposure Questionnaire

After the generic socio-demographic and health questionnaire, parents were asked to fill out a face exposure questionnaire (Table S1A and B for the English translation). The items of this section were inspired by two existing face exposure questionnaire developed for a parental-report use (Rennels & Davis, 2008). We adapted the Infant-Individual Interaction Scale (ICFMIS), which describes the interaction of the infant (distance, attention) with unfamiliar individuals and to characterize them (age, race, gender), as well as the Infant-Caregiver and Family Member interaction Scale, which aims is to characterize the duration and intensity of the interaction between the infant and familiar individuals. As the questionnaire was collected in the lab, and not on a 1-week in situ collection period as the original scales intended, we adapted the items to collect estimated average interaction frequency, durations, and sex information, only for parents, familiar adults and unfamiliar adults, based on recent events.

More precisely, the section introducing the questionnaire was clearly entitled “Exposure to faces from men and women” and a subtext explained to parents that we aimed to document the current usual exposure of their infants to both known and unknown faces of each sex (see Supplementary material). The questions were presented in a fixed order and covered three main types of interactions. (1) The first series asked the average frequency and number of different adult contacts their child had in the past month, separately for men and women adults, using four *weekly* frequency categories (0, 1– 5, 6–15, >15). The past month served as the reference period to account for recent events from a defined time window. Parents were asked to additionally report if the past month’s activities were typical of their usual routine. (2) The second series asked whether their child had regular (weekly) contact with childcare providers other than themselves (grandparents, childcare professionals, nanny/babysitter, other adults such as parent’s friends), and whether each of these contacts was with men, women, both, or none. These questions were formulated to help parents focus on regular contacts that would be meaningful for the infant, that is, caregiving-type interactions (e.g., not friends visiting while the infant was asleep). When parents reported such a contact, they were asked to specify its frequency and the infant’s age when this routine began. (3) Lastly, for each parent, we separately assessed the average *daily* frequency of four types of parent-child interaction during the last week, defined by physical distance, duration, and degree of eye contact, following the original ICFMIS: *fleeting* (>2 m apart, <10 s, rare eye contact), *brief* (1–2 m apart, 10 s–1 min, occasional eye contact), *moderate* (60 cm–1 m apart, 1–5 min, eye contact at least half the time), and *high* (< 60 cm apart, ≥ 5 min, eye contact most of the time) involvements. Daily frequencies were reported using four categories (0– 5, 6–10, 11–20, 20+). “The past week” served as reference period for parents to facilitate the recollection of recent events. We additionally assessed whether the frequency of the corresponding types of involvement (fleeting, brief, moderate, high) had changed since the previous month (more, the same, or less). Finally, for each session, we collected information about who filled out the questionnaire (mother, father, or both).

### Stimuli

Stimuli consisted of face and non-face color images, validated for use in infants from 2 months of age in a previous study (Rekow et al., 2026). The set comprised N = 238 color and square stimuli in total, with 68 faces (34 females) and 170 non-face stimuli (animals, plants, manufactured objects, see Figure 1 for examples). Items depicted in the image were presented across various locations (centered and off-centered), viewpoints and exemplar variety, and within the original background of the image. Importantly, the set was recently used to study face-sex perception in adults, who reliably classified the faces by sex and showed differential neural responses to faces of men and women (Rekow & Röder, 2026). The 400 × 400 px stimuli were displayed in the center of a uniform gray background (138 in RGB levels). The monitor was a 3840 by 1080 pixel-wide screen using a 120-Hz refresh rate (i.e., 20 frames per stimulus cycle at 6 Hz).

**Figure 1.**
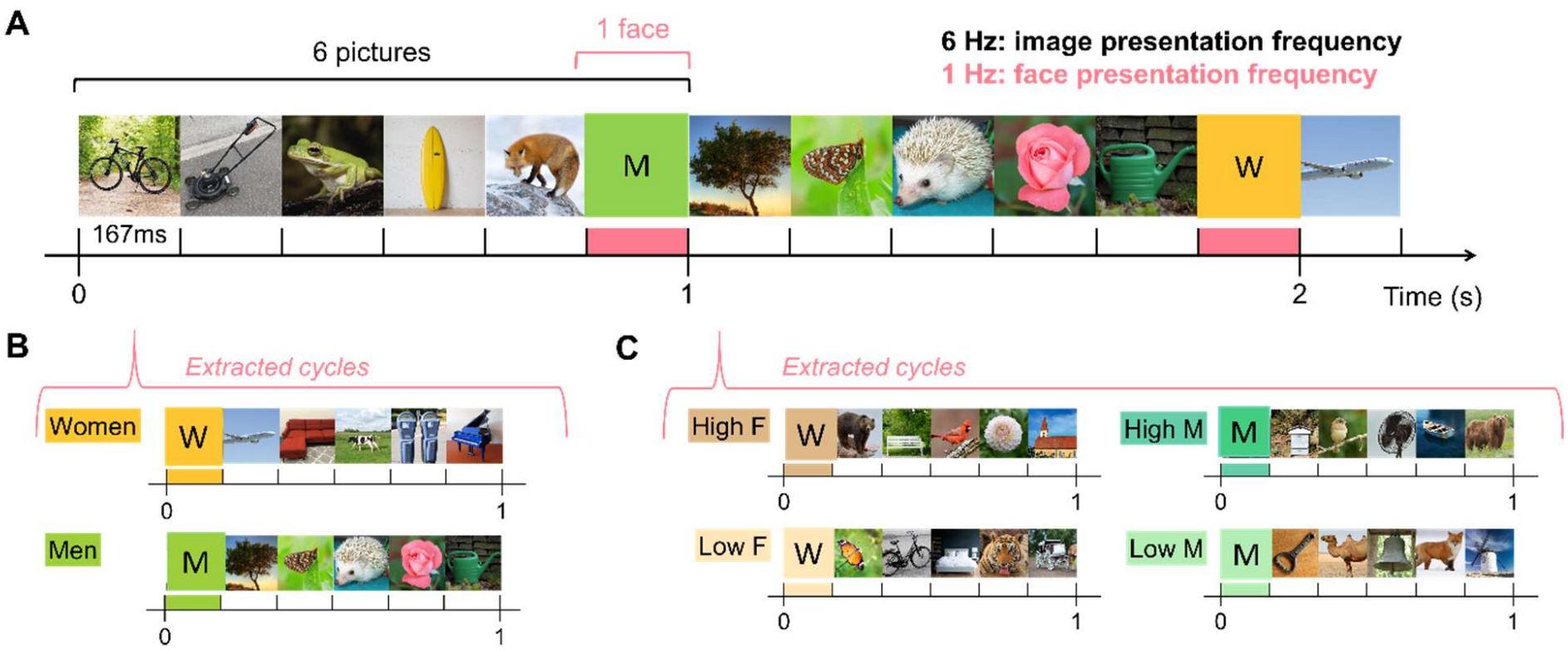
Stimuli and design used in the experiment. *Note.* **A.** Example of 2 seconds of a 36-s-long fast periodic visual stimulation sequence presenting 6 stimuli per second (6-Hz image presentation frequency) including 1 face (for the preprint purpose presented as **M** for man and **W** for woman) once every 6^th^ stimulus (1-Hz face presentation frequency) in a random order, thereby mixing all faces. **B.** Extraction of 1-Hz cycles according to face-sex from the original sequences. EEG epochs corresponding to a succession of women or men’s faces among objects were separated for the analysis. **C.** Extraction of 1-Hz cycles according to sex distinctiveness within each face-sex to separate EEG epochs corresponding to series of cycles containing either women’s face with high or low rated femininity (High F, Low F, respectively), or men’s face with high or low rated masculinity (High M, Low M, respectively). **Alt text Figure 1.** The figure displays different stimuli arranged to represent one of the possible combinations for the FT-EEG sequence, where one different face appears following 5 nonface stimuli, the face can be of a man or woman (each sex displayed 17 times per sequences), here counterbalanced for the illustration.

### Design

The design consisted of a single condition (faces embedded at 1 Hz within 6-Hz streams of visual stimuli, see below and Figure 1A), repeated ad libitum for each infant. The neural categorization of faces from men and women was reconstructed *a posteriori* based on the differentiated triggers available in the EEG signal (Figure 1B and 1C).

Parents were initially contacted to register in our contact list after being identified from the city birth registry. Registered families were then invited to take part in a first study, without committing to a second session. We kept the cross-sectional/longitudinal recruitment opportunistic to avoid inflating the drop rate. Parents were informed through our recruitment letter that they might receive more invitations in the future and would be free to take part or not, without jeopardizing their registration in our list. Each session proceeded in a similar way: following the parent’s consent signature and capping of their infant, an indefinite number of sequences were presented to the infant until they showed manifest disinterest or at parental request, after which, the parents filled out the questionnaires and a gift (toy or baby book of an approximate value of 10€) was offered as a token for their participation.

During the testing phase, infants were placed in a highchair or on their parent’s lap at a 60-cm viewing distance from the screen (visual angle ≈ 23.5°). The experimenter launched the sequences manually when they saw through the webcam that the infant was looking toward the screen. In case of sporadic disinterest or looking away, short toy sounds (e.g., chimes) were played from behind the center of the screen to reorient the infant’s gaze towards it. As these sounds were only short and infrequent, they did not impact the FT-EEG recording and frequencies of interest. Across the total of 121 valid test sessions (N = 30 infants recorded twice, and N = 61 infants recorded once), we recorded an average of 6.37 sequences per infants (range: 2–14, see Table 2 for details per sample). We later assessed visual attention on a trial-by-trial basis before the final inclusion of data in the analyses (see next section).

**Table 2.** Information on the stimulation sequence per group.

|  | ***Main analyses*** |  | ***Complementary analyses*** |  |  |  |
|  | ***Longitudinal*** |  | ***Single-session*** |  | ***Full sample*** |  |
|  | ***2 months*** | ***5 months*** | ***2 months*** | ***5 months*** | ***2 months*** | ***5 months*** |
|---|---|---|---|---|---|---|
| ***N sequence acquired*** |  |  |  |  |  |  |
| mean | 7.73 | 7.43 | 6.59 | 3.91 | 7.17 | 5.61 |
| SD | 3.25 | 2.39 | 2.47 | 1.23 | 2.93 | 2.58 |
| range | 2–12 | 2–14 | 2–10 | 2–6 | 2–12 | 2–14 |
| ***N sequence excluded*** | 21/455 (5%) |  | 25/316 (8%) |  | 46/771 (6%) |  |
| mean | 0.37 | 0.33 | 0.59 | 0.25 | 0.47 | 0.29 |
| SD | 0.76 | 0.66 | 1.21 | 0.67 | 1.01 | 0.66 |
| range | 0–3 | 0–2 | 0–4 | 0–2 | 0–4 | 0–2 |
| ***N faces per sex*** |  |  |  |  |  |  |
| mean | 125.23 | 120.70 | 102.00 | 61.16 | 113.81 | 90.48 |
| SD | 54.58 | 40.02 | 40.13 | 21.42 | 49.03 | 43.18 |
| range | 34–204 | 34–221 | 34–170 | 34–102 | 34–204 | 34–221 |
| ***N low/high faces per sex*** |  |  |  |  |  |  |
| mean | 63 | 60 |  |  |  |  |
| SD | 27.3 | 20 |  |  |  |  |
| range | 17–102 | 17–111 |  |  |  |  |

*Note.* For the single-session sample, the majority of the 5-month-old infants had participated in the 2-condition study from Rekow et al. (2026), where two sets of stimuli were compared. As a result, less data were available with this set of stimuli.

### FT-EEG Procedure

As mentioned above, the FT-EEG experiment followed the procedure described in Rekow et al. (2026). We used Psychopy (version 2023.2.1, Peirce et al., 2019) to present the periodic sequences using an available template (Rekow, 2024, 2026). The stimulation sequences lasted 35.667-s, beginning on a 0.833-s fade-in, followed by 34 s at full contrast and ending on a 0.833-s fade-out. The base rate of stimulus presentation was set at 6 Hz (6 images/s, i.e., 167 ms per stimulus), and face stimuli were inserted as every 6^th^ stimulus, thereby tagged at 1 Hz (once per second, 1-s interval between two faces, Figure 1A). As a result, we could isolate two distinct periodically elicited neural responses in the EEG spectra: the 6-Hz general visual response and the 1-Hz face-selective response. The stimuli depicting women and men’s faces were divided into two subsets to maintain a 17:17 ratio across sequences, so that two consecutive sequences presented the total of 34 faces of each sex. Within each sequence, face-sex stimuli were shuffled and drawn randomly. In other words, faces of the same sex were equally distributed across sequences, but could occur in a row for successive cycles (maintaining a fixed 1-s interval).

### Eeg Acquisition and Preprocessing

We recorded the electroencephralograms continuously from an EasyCap active montage of 34 channels (10‒10 classification system, setting AFz as passive ground and Cz as reference) with an acquisition sampled at 1000 Hz.

The preprocessing of the data followed a standard pipeline for infant EEG data (Kiseleva et al., 2024; Rekow et al., 2024, 2026). In a first step, all individual datasets were bandpass filtered between 0.1 and 49 Hz (4th order Butterworth filter), down-sampled to one fifth (200 Hz) and cropped into 36-s-long segments starting from the sequence onset (i.e., including +333 ms after fade-out). The Artifact Blocking algorithm (threshold: ±500 μV, window: 36 s, (Fujioka et al., 2011; Mourad et al., 2007)) was applied to all datasets to reconstruct noisy signal portions exceeding the defined threshold. No electrode was interpolated. Next, we re-referenced all electrodes to a custom average that excluded electrodes, which have no anterior counterparts in the montage (see Figure SXX). Including them would have overweighted posterior sites and biased the reference toward occipital activity. In a second step, we screened every individual 36-s epoch for inclusion, using a data-driven approach derived from the 6-Hz general visual response (Peykarjou, 2022). On epochs segmented from 0.833 s for a duration of 34 s (exactly 34 face cycles), we first calculated an FFT and then Z-scores for each frequency bin, using the neighboring bins as noise estimation. Noise was estimated from 32 neighboring bins (16 on each side, excluding the immediately adjacent bins as well was one min and one max value), with the closer range of 1^st^ to 5^th^ bin used for baseline correction and the further range (6^th^‒16^th^) for Z-score calculation. Epochs with at least one Z-score > 1.64 (p < 0.05, one-tailed) over O1, Oz or O2 at 6 or 12 Hz were retained for further analyses. Epochs failing to meet this criterion were excluded from the datasets obtained from Step 1 (see detail of epoch inclusion in Table 2).

In a third step, we prepared the resulting sequences for analysis by chunking the cycles according to each analysis plan. For the full sequence (where faces are still mixed across face-sex), we cropped each epoch starting from the occurrence of each face for a duration of 1 second. The resulting epochs were linearly detrended, re-concatenated in time back together (preserving the initial cycle order) and chunked into segments of 17 seconds (17 cycles). This procedure was performed on the full sequences as well so that all analyses were aligned on the same parameter and frequency resolution for comparison. To isolate sequences representing the categorization of women and men’s faces, we sorted each cropped and detrended face-cycle of 1 second according to face-sex (Figure 1B), concatenated in time the corresponding cycles and chunked into 17-s segments the resulting arrangement. For the differentiation of the sequences based on low or high masculinity/femininity (only performed on the longitudinal sample’s datasets), the procedure was identical after the sorting the cycles according to each of the 4 subcategories (high- and low-femininity female faces; high- and low-masculinity male faces, Figure 1C). The detail of the resulting amount of face cycles for each analysis is presented in Table 2. All resulting reconstructed sequences were composed of 17 face cycles, that is, they lasted 17 seconds exactly, and presented a frequency resolution of one bin every ≈ 0.0589 Hz.

In a fourth step, all individual datasets resulting from Step 3, that is, for each individual: epochs from the full sequence, epochs from the face-sex sequences (male, female), and additionally for the longitudinal sample, epochs from the sequences with sex distinctiveness (high/low vs. male/female), were averaged in the time domain respectively for each condition, to obtain one single averaged epoch per individual and condition. These representative epochs were then converted in the frequency domain by calculating a fast Fourier transform (FFT).

As fifth step, we used a standard data-driven criterion to determine the range of harmonics (integer multiples) to consider in the 1-Hz and 6-Hz response separately, and selected the regions of interest. The harmonic selection was made once, on the full-sequence data. Each individual spectrum was baseline corrected using 3 bins on each side (noise estimation described at Step 2 was adapted to the frequency resolution of the 17-s-long epochs) and averaged across individuals, before computing group Z-scores on the average of all electrodes (using 4‒8^th^ bins as noise range). Z-scores were considered significant at Z > 1.64, p < 0.05 (one-tailed), and the harmonics were included as long as they were significant (Retter et al., 2021). As a result, 5 harmonics were retained for each response, namely, 1 to 5 Hz for the face-selective responses, and 6 to 30 Hz for the general visual response. The amplitude signal was summed across those 5 harmonics, respectively for each response, to represent a single value per participant and condition. The ROI selection was made based on visual inspection and in line with previous studies on face categorization in infants (de Heering & Rossion, 2015; Kiseleva et al., 2024; Leleu et al., 2020; Rekow et al., 2020, 2021). For the 6-Hz general visual response, we used a single middle occipital ROI, mO, comprising O1, Oz, O2. For the 1-Hz face-selective response, we created 3 ROIs: left/right occipital temporal areas (lOT and rOT) composed of P7/8, PO7/8, P9/10, P3/4, PO3/4 and a middle occipital ROI (mO), averaging O1, Oz, and O2.

The signal of each individual, across all available conditions (full sequence, face-sex, sex distinctiveness) was summed across the respective range of harmonics to isolate the face-(sex)-selective response and the general visual response in discrete summed values. Those values were used in subsequent analyses. Individual Z-scores were also computed, as described in Step 5 except that they were performed on summed individual spectra to obtain individual significance on the overall response, within each condition, frequency response, and for each ROI.

### Questionnaire Data Cleaning and Preparation

Face exposure data were missing for three 2-month-old infants of the longitudinal sample, because the face exposure questionnaire in its final form was introduced only after they had participated.

The parental exposure was recoded in a single unit in time, following the correspondence values assigned for involvement types from Rennels & Davis (2008): fleeting = 5, brief = 35, moderate = 180 and high = 360 seconds. Since we asked parents to also give a daily frequency estimate for each type of interaction using a frequency range in 4 classes (1-5, 6-10, 11-20, >20), we recoded the following using a representative single value of each class (i.e., 3, 8, 15 and 35, respectively). A total score, representing the estimated daily exposure, was then calculated individually for each parent, by multiplying the interaction duration by the reported frequency estimate. The four scores obtained for each parent were then summed together for each infant, resulting in a daily cumulative score of parental exposure per infant and parent. For an easier representation, the score (initially in seconds) was converted into minutes (divided by 60).

The exposure to other frequent adults (grand-parents, nannies, childcare professionals, or other friends of the family) did not record frequency as the entries were supposed to correspond already to frequent, i.e., weekly, interactions. For each of the four contact types, the presence (1) or absence (0) of male and female adults was coded separately. The value 1 could be coded from “woman” or “man” only, or from “both”, in which case, the value 1 was attributed once for each gender. Next, we made a single score for each gender, by summing the values of male and female individuals across the 4 types of interacting adults listed (grand-parents, nannies, childcare professionals, or other friends of the family), because the vast majority of entries resulted in 0 (no interaction). The verbatim answers regarding the actual frequency and history of this routine were treated manually and the history was recoded by converting time information in days corresponding to the infant onset age (e.g. “since birth” = 0 days, “since the age of 3 months” = 90 days).

The exposure to unfamiliar male and female individuals was characterized from the weekly frequency of encounters and the number of different individuals per gender. Following the procedure previously described for the parents, the frequency scores were recoded according to a representative value of the class (0 into 0, 1-5 into 3, 6-15 into 8 and 15+ into 18). The same applied here for the number of different individuals. We thus obtained for each infant an estimate of how many individuals per gender they encountered on a weekly basis.

Finally, comprehensive scores were computed. For the parental exposure, a single “Parent score” was calculated using (maternal time – paternal time)/(maternal time + paternal time). Positive scores indicated greater exposure to the mother, negative scores greater exposure to the father, and a score of zero indicated equal exposure to both parents. For the non-caregiver exposure, we collapsed together the number of familiar adults with the number of unfamiliar adult individuals, and whenever infants met familiar noncaregiver adults, the overall frequency of meeting other adults gained a value of 3 points (based on parent’s verbatim on this item, the most representative was a 1-5 weekly frequency, thus recoded 3).

### Statistical Analyses

The main analyses addressing our developmental question focused on the longitudinal sample, which was used in all analyses described below unless stated otherwise. Because the analyses involved repeated observations within infants and, in some cases, incomplete observations, linear mixed-effects models (LMMs, *lme4* package in R) were used as the primary frequentist framework. Fixed effects corresponded to the experimental factors relevant to each analysis, and participant was included as a random intercept. The use of LMMs additionally allowed participants with incomplete observations to contribute their available data to the analyses. Fixed effects were evaluated using Type III analyses of variance, with denominator degrees of freedom estimated using Satterthwaite’s approximation. They were reported using F and p-value. In addition, frequentist analyses were complemented by Bayesian statistics to support the findings or favor their absence (Dienes, 2014).

In a first analysis, we first examined whether the previously reported findings on face-selective neural activity could be replicated using the 1 Hz/6 Hz paradigm, as recent findings challenged this view (Yan et al., 2024) and the previous study (Rekow et al., 2026) which overlaps with our own (but less so with the Longitudinal sample) had only a single sample from 2 to 5 month old infants. Thus, we first assessed the presence of each neural response (1 Hz and 6 Hz, summed across their respective harmonics) from the full-length “all faces” sequences, using one-sample one-tailed t-tests against zero, testing the hypothesis that response amplitudes were greater than zero (noise level). Developmental differences were then examined using dedicated LMMs for the amplitude (summed across 5 harmonics) of each visual response, with Age entered as a fixed effect. For the 1-Hz face-selective response, ROI and the Age × ROI interaction were additionally included as fixed effects. In both models, participant was included as a random intercept to account for the repeated measurements obtained from the same participants. The models can be found in Table S2.

The second analysis addressed the core research question of whether face-selective neural responses differed when elicited by women versus men’s faces. To do so, we used the datasets separated by face-sex, for 1 Hz and 6 Hz, respectively. One-sample t-tests against zero were first used to assess the presence of significant responses across Age and Face-Sex conditions. Separate LMMs were then fitted to examine the effects of Age and Face-Sex and their interaction. For the 1-Hz response, ROI and its interactions with the other experimental factors were additionally included (Table S2). This analysis was subsequently extended to the full available infant sample by including the additional N = 61 infants tested in a single-session. In that case, Sample (longitudinal, single-session) was additionally entered as a fixed effect, together with its interactions with the other experimental factors (see Table S3 for the corresponding models).

Face exposure questionnaire data were analyzed using LMM to examine the effects of Age (2 vs. 5 months), Individual (e.g., mother vs. father; female vs. male), and their interactions. Participant was included as a random intercept to account for repeated measurements within individuals. Separate models were fitted for each measure of face exposure, including Daily exposure to parents (Individual: mother, father), the Number of frequently encountered familiar non-caregivers (Individual: female, male), and both the Number of different individuals and Weekly frequency of encounters with unfamiliar strangers (Individual: female, male).

We conducted two additional analyses restricted to the longitudinal sample, as it contained the fewest missing observations and was acquired specifically to address the developmental questions of interest. We first examined if the face exposure scores could predict the individual neural responses (H4) using Pearson correlations with the available data. Second, we examined the effect of sex distinctiveness. Following the same analytic logic as for the main research question, we used the sequences segregating sex distinctiveness. The gender judgments were obtained in a previous study in an adult sample (Rekow & Röder, 2026) and served to classify the faces into 4 conditions: low femininity (Low F) and masculinity (Low M) and high femininity (High F) and masculinity (High M). The presence of a response in each of the four conditions was assessed using one-sample t-tests against zero, and analyzed using dedicated LMM. Age (2 and 5 months), Face-Sex (female and male), Distinctiveness (low and high), and, for the 1-Hz response, ROI, were entered as fixed effects, together with all interactions among these factors. Participant was included as a random intercept (Table S3).

For all frequentist tests, the significance threshold was set at p < .05. Significant main effects and interactions were followed up using pairwise contrasts of estimated marginal means derived from the fitted LMMs. Where relevant, p-values were adjusted for multiple comparisons using the Holm procedure and were reported as *p*_corr_.

For each analysis, Bayesian model comparisons were conducted using the *anovaBF* function from the *BayesFactor* package (Morey & Rouder, 2023). Experimental factors and their interactions corresponding to the frequentist analyses were included in these models, with participant specified as a random effect. Using a top-down model comparison approach, each effect was evaluated by comparing the full model against an otherwise identical model in which the effect of interest was omitted (10,000 iterations). Bayes factors therefore quantified the relative evidence for retaining/omitting each effect from the full model, with BF_01_ > 1 indicating evidence in favor of omitting the effect, and BF_01_< 1 indicating evidence in favor of its inclusion. Resulting BF_01_ were further interpreted according to Jeffrey’s scale (Jeffreys, 1991).

## Results

### Face Exposure Results

Face exposure was measured during each visit, resulting in N = 106 outputs (121 sessions – 15 missing entries, see method section above). We present below the results for the Longitudinal sample only (N = 57 entries, missing data of N = 3 infants at 2 months). At 2 months of age, the questionnaire was completed by both parents in 37% of cases (10/27), by the mother alone in a slight majority of cases (17/27, 63%). At 5 months of age, the proportion of questionnaires completed by the father alone was low (3/30, 10%), whereas completion by the mother alone increased (25/30, 83%) and joint completion by both parents decreased (2/30, 7%).

The analysis on time exposed to each parent as a function of Age revealed a clear advantage for the exposure to the mother (main effect of Individual, F (1, 80.77) = 4.47, p = .038) with 1.7 times more exposed time (mean ± SEM: 225.62 ± 13.74 min) than to the father (132.11 ± 12.87 min), which was supported by Bayesian analysis (extreme evidence: BF_01_ < .001). No effect of Age or interaction were found (ps > .15, moderate evidence: BF_01_ ≥ 3, Figure 2A). The conversion of these exposure times into a differential Parent score showed that 5 families declared an equal parenting time (Parent score = 0), 49 obtained a positive score (representing a maternal bias, range: 1.67–309.33) and 3 families obtained a negative score (paternal bias, range: -46.67– -1.67, Figure 2A).

**Figure 2.**
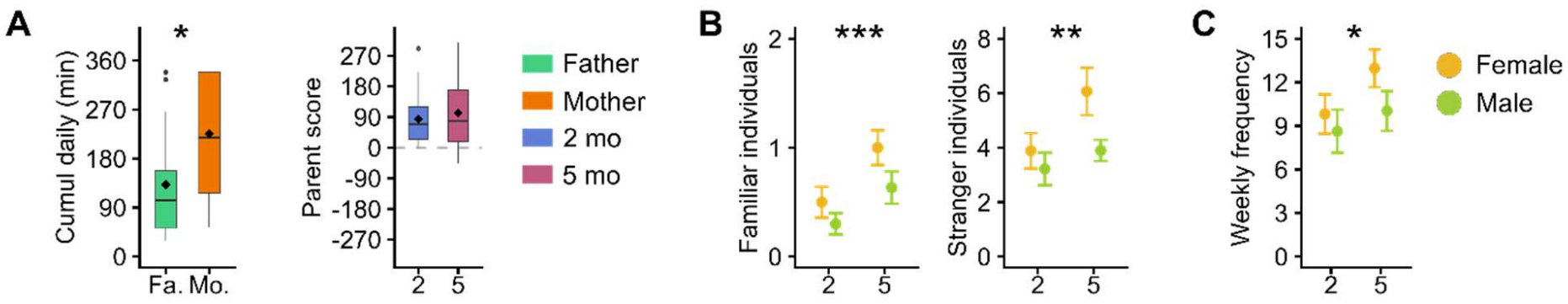
Face exposure scores for the Longitudinal sample (N = 30, 3 missing data at 2 months old). *Note.* **A. Left.** Boxplots of the cumulative daily exposure (in minutes) to the father (green) and the mother (orange) across age. **Right.** Boxplots of the Parent score representing the individual bias at each age (blue: 2 months old, maroon: 5 months old) toward each parent. The positive polarity represents a maternal bias and the negative polarity the paternal bias. Within each boxplot, the vertical line represents the median value and the black diamond the arithmetic mean. **B.** Mean number of familiar (**left**) and stranger (**right**) individuals met on a weekly basis according to their parent-reported gender (yellow: female, green: male) within each age group. **C.** Mean weekly frequency of encounter with adults outside the parental dyad, collapsed across familiar non-caregivers and stranger adults according to their parent-reported gender (yellow: female, green: male) within each age group. The dot represents the group mean and the error bars the standard errors of the mean. * : p < .05; **: p < .01; ***: p < .001. **Alt text Figure 2.** The figure presents 5 graphs, two for A, with boxplot of cumul exposure (in min) for father and mother, and boxplot of parent score according to age: at both age the boxplot are in majority overlaying the positive score which represents more time spent with the mother on average. In B, two graphs illustrate the mean and SEM for number of familiar men and women individuals by age (more individuals on average at 5 months), and number of stranger men and women individuals by age (more individuals on average at 5 months). The last graph in C represents the weekly frequency of men and women encounters according to age, here again 5 months infants have the advantage.

According to parents’ verbatim reports, regular exposure to familiar adults began, on average, at 18 days of age (SD = 29 days; range: birth to 3 months). The number of adults encountered per week significantly changed with Age (main effect: F(1, 87) = 16.52, p < .001), with infants encountering more familiar non-caregiver adults at 5 months (0.82 ± 0.11) than at 2 months (0.40 ± 0.09). Bayesian model comparisons provided strong evidence for the effect of Age (BF_01_ < 0.1). No other main effects or interactions were observed (all p > .41, BF_01_ > 0.77).

For mean weekly interaction frequency with strangers, there was a marginal Age effect (F(1, 84.15) = 3.75, p = .056), with a higher frequency at 5 months (9.9 ± 0.88 interactions/week) than at 2 months (8.2 ± 0.93), although the Bayesian analysis only provided anecdotal evidence in favor of the inclusion of this effect in the model (BF_01_ = 2.2). No other main effects or interactions were observed (all p > .11, BF_01_ > 2.3). For the number of unfamiliar strangers encountered weekly, a significant main effect of Age was observed (F(1, 85.1) = 7.57, p = .007), with infants encountering more strangers at 5 months (4.98 ± 0.49) than at 2 months (3.56 ± 0.43) however the Bayes factor provided only an anecdotal evidence in favor of this effect’s inclusion (BF_01_ = 0.58). No other main effects or interactions were observed (all p > .16, BF_01_ > 0.6).

Accordingly, when familiar non-caregiver and stranger adult data were combined, we obtained a significant Age effect both for the number of individuals met weekly (F(1, 87) = 18.06, p < .001), and the overall frequency of interactions (F (1, 83.92) = 5.89, p = .017). In both cases, the advantage was found for 5 month-old infants (N individuals: 5.8 ± 0.5, frequency of encounters: 11.5 ± 0.95) compared to 2 month-olds (3.6 ± 0.45 and 9.22 ± 0.99, respectively). Bayesian analyses provided strong evidence for the consideration of an Age effect on the number of individuals met weekly (BF_01_ = 0.04), and an anecdotal evidence for the inclusion of the Age effect on the overall frequency of interactions (BF_01_ = 1.5). For the frequency of interactions, a trend toward Adult Gender (F (1, 81.02) = 3.68, p = .06, anecdotal evidence: BF_01_ = 1.8) favored weekly female encounters (11.47 ± 0.95) against their male counterparts (9.37 ± 1). A main effect of Adult Gender was found on the number of weekly encountered individuals (F(1, 87) = 10.37, p = .002, strongly supported by the Bayesian analysis with BF_01_ = 0.03) with more female (5.5 ± 0.58) than male (3.87 ± 0.37) adults met weekly. A marginal effect toward a Gender × Age interaction was also observed for this measure (F(1, 87) = 2.80, p = .09), for which the Bayesian analysis provided only moderate evidence for the inclusion of the interaction (BF_01_ = 3.34). Exploratory decomposition of this interaction suggested a Gender effect at 5 months, but not at 2 months (t(87) = 3.46, *p*_corr_ < .001), with higher number of female than male individuals (estimate means ± SEM: +2.53 ± 0.73). An Age effect was observed for female individuals (t(87) = 4.19, *p*_corr_ < .001), with more individuals at 5 than 2 months (estimate means ± SEM: +3.07 ± 0.73), whereas the corresponding contrast for male individuals was not significant (t(87) = 1.82, *p*_corr_ = .072).

In sum, the longitudinal data indicate that the relative amount of daily exposure to mothers and fathers remained stable across age, with a consistent bias toward maternal exposure. In contrast, infants’ exposure to other adult faces increased between 2 and 5 months, both in terms of the number of individuals encountered and the overall frequency of interactions. Exploratory analyses additionally suggested a possible age-related change in the sex composition of encountered adults, with higher exposure to female than male individuals at 5 months in this sample of infants.

### Neural Face-Selective Activity As A Function Of Face-Sex

The first part of the EEG data analyses aimed to confirm the presence of neural face-selective activity in the Longitudinal sample since another study using a slower frequency presentation failed to detect face-selective activity in their younger infant group (Yan et al. 2024). Thus, we first assessed and characterized the face-selective activity across the 2 and 5 month-old infants. This analysis also served to validate the segmentation procedure, since the full sequences were reconstructed from 1-s cycles while preserving the original order of faces.

As visible from the spectrum (Figure 3A), the 6 Hz stimulation elicited clear and well-defined periodic responses in the EEG. Tested against 0 in each group (signal > noise, one tailed), it was found significant both at 2 (t(29) = 6.78, *p*_corr_ < .001) and 5 (t(29)=7.06, *p*_corr_ < .001) months of age. The LMM revealed no effect of Age (F (1.29) = 0, p = .99) and the Bayesian model comparison further favored the model without Age (moderate evidence: BF_01_ = 3.89). The group Z-score reached Z = 91 across ages (Table S4 for details). The summed response over mO was of 3.38 ± 0.34 µV (mean ± SEM) across ages (2 months: 3.38 ± 0.5, 5 months: 3.38 ± 0.48 µV, Figure 3B)

**Figure 3.**
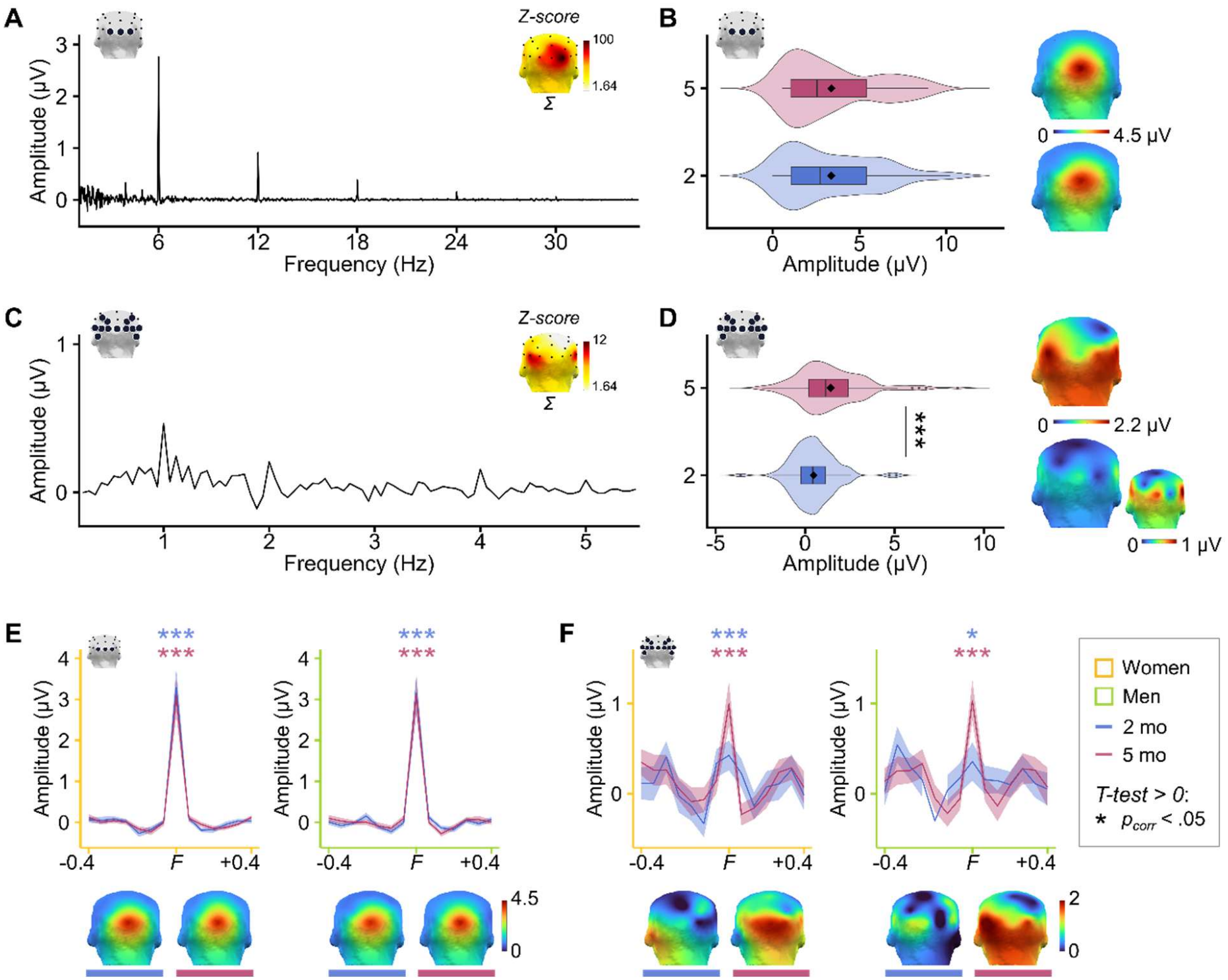
Spectra and summed amplitude for the general and face-selective responses at 2 and 5 months of age. *Note.* **A.** Baseline-corrected amplitude spectrum displaying the 6 Hz general visual response over 5 harmonics (up to 30 Hz), from the middle occipital ROI. **B.** Boxplots of the 6-Hz general visual response summed across the 5 harmonics measure at 2 (blue) and 5 (maroon) months of age along with the corresponding 3D-head topographies. **C.** Baseline-corrected amplitude spectrum displaying the 1 Hz face-selective response over 5 harmonics (up to 5 Hz), from the average of the three ROIs. **D.** Boxplots of the 1-Hz general visual response summed across the 5 harmonics measure at 2 (blue) and 5 (maroon) months of age along with the corresponding 3D-head topographies. Within each boxplot, the line represents the median value and the black diamond the arithmetic mean. Spectra for the 6-Hz general visual response over mO **(E)** and for the 1-Hz face-selective response summed over the average of lOT, mO and rOT **(F)**. Each spectrum displays the amplitude (µV) over the peak (*F*) representing the sum of the 5 harmonics. The measure at 2 (blue) and 5 (maroon) months of age is presented both for the women (left, yellow) and men (right, green) sequences. Below each spectrum, 3D head-maps display the topography according to each age and face-sex. ***: p_cor_ < .001 **Alt text Figure 3.** In A and C, the spectra (amplitude by frequency) illustrate the harmonics and surrounding noise for the general (A) and the face-selective (C) responses. In B and D, boxplot with violin plots illustrate the respective distribution of the amplitude by age, along with the topographies, and illustrate that there is an age effect (5 > 2 months) for the face-selective (D) but not the general visual (B) response. In E and F, one graph per face-sex superimposes the lineplots at 2 and 5 months, with signal significance represented by asterisks above each peak. All responses are significant.

The 1-Hz face-selective response was noticeable on visual inspection of group spectral data (Figure 3C). The student t-tests were found significant again for each age group (ts > 3.5, *p*_corr_ ≤ .001). Group Z-scores were significant overall (Z_avg_ = 17) and over each ROI (Z_lOT_= 10.5, Z_mO_=9.1, Z_rOT_=13.4, Table S4). A main effect of Age was found (F(1, 145) = 17.33, p < .001), with 5-month-old infants showing a stronger overall response (1.43 ± 0.20 µV) than 2-month-old infants (0.48 ± 0.13 µV, Figure 3D). This effect was extremely supported by Bayesian model comparison (BF_01_ < 0.002). No other main effects or interactions were observed (all p > .61, moderate evidence: BF_01_ > 6.7).

Next, we analyzed the signal from the reconstructed segments to compare the face-selective activity as a function of face-sex. The 6-Hz response (5 harmonics) was significantly above noise level in all age and face-sex conditions (ts > 6, *p*_corr_ < .001, Table S5 for details). The LMM revealed no significant difference across Age (F (1, 87) = 0.1, p = .74), Face-sex (F (1, 87) = .02, p = .88), or their interaction (F (1, 87) = .04, p = .83), resulting in a mean amplitude of 3.18 ± 0.36 µV. The Bayesian analyses provided moderate evidence for the null hypotheses accordingly (BF_01_ values of 5.4, 6.5 and 4, respectively).

The 1-Hz face-sex-selective response, summed across 5 harmonics, was found significant above noise level at both 2 months (women’s faces: t(29) = 3.54, *p*_corr_ = .001; men’s faces: t(29) = 2.17, *p*_corr_ = .03) and 5 months of age (women’s faces: t(29) = 4.68, *p*_corr_ < .001; men’s faces: t(29) = 5.47, *p*_corr_ < .001, Table S5 for details). The LMM revealed a main effect of Age (F (1, 29) = 10.05, p = .001, moderate evidence: BF_01_ = 0.06), in line with the previous analysis on the full sequences, with a higher amplitude response at 5 months old (1.18 µV ± 0.16 µV) than at 2 months of age (0.53 ± 0.14 µV). Crucially for our purpose, no effect of Face-sex was found (F (1, 29) = 0, p = .94), which was further supported by moderate evidence in favor of the null hypothesis (BF_01_ = 8.5). No other effect or interaction were found (F < 2.3, p > .11, BF_01_ > 3.7).

To examine whether the pattern observed in the longitudinal cohort generalized to the full-available sample, we extended the LMM analyses to include the additional infants tested at a single time point (N = 29 at 2 months and N = 32 at 5 months). Sample (longitudinal vs. single-session) was therefore included as a further fixed factor (Table S3), allowing us to test whether neural responses, and, critically, the effects of Face-Sex and Age × Face-Sex, differed as a function of sample membership. Overall, the results were consistent with those obtained in the longitudinal cohort, with no evidence of Face-Sex effects or Age × Face-Sex interactions at either 6 Hz or 1 Hz. The only notable difference was a main effect of Sample for the 1-Hz face-sex-selective response, with higher amplitudes in the longitudinal (0.85 ± 0.11 µV) than in the single-session (0.36 ± 0.12 µV) sample, F(1, 78.55) = 6.37, p = .014 (BF_01_ < 1). The main effect of Age was also replicated, F(1, 329.54) = 7.86, p = .005 (BF_01_ < 1). Bayesian analyses further supported the absence of Face-Sex effects and interactions (BF_01_ range: 3.8‒26.2). Thus, the absence of differential neural responses to women’s and men’s faces was not specific to the longitudinal cohort.

### Additional Analyses: Face Exposure And Sex-Distinctiveness

Finally, we analyzed whether the exposure to the parents could predict the neural response at each age. Using the comprehensive Parent score (N = 27 at 2 month and N = 30 at 5 months) and the amplitude difference of the neural activity to women compared to men’s faces, we calculated Pearson’s correlations. No significant association was observed at either age or frequency (ps > .17). Combining the age groups did not change the output of the correlations. Altogether, no evidence was found that individual differences in parental face exposure predicted neural sensitivity to women or men’s faces at either age tested here.

Furthermore, no effect of sex distinctiveness reached significance and Bayes analyses provided moderate to strong evidence to ignore these effects. The detailed outcomes of these analyses are presented in Supplementary Results I-II, and Figures S1-S2.

## Discussion

The purpose of this study was twofold: we aimed to provide the first longitudinal investigation of face-selective neural responses as a function of face-sex in infants younger than 6 months and to characterize these responses relative to individual face exposure. Using an original FT-EEG approach to extract responses to women vs. men’s faces collected within the same sequences, we reported robust periodic neural responses at both the general stimulation frequency (6 Hz) and the face-selective frequency (1 Hz) from 2 months of age. While the general visual response remained stable across age and face-sex, the face-selective response markedly increased between 2 and 5 months whether considering face-sex together or separately. Crucially, we found no effect of face-sex, with similar amplitude levels in response to faces of men or women, leading to a null effect supported by Bayes factors and analyses in a larger sample. More subtle face-sex distinctiveness also provided a null effect on the general and face-selective response at either age tested. In line with previous reports, infants in our sample had a greater exposure to female caregivers and overall, more encounters with female adults. However, despite this exposure asymmetry, individual differences in parental exposure did not predict neural responses to faces. In sum, our results showed that early neural face processing developed substantially between 2 and 5 months while remaining comparable across female and male face categories.

The 6-Hz general visual response was found consistent across age and conditions, providing a similar amplitude level across the different analyses, with Bayesian analyses supporting null effects for age and face-sex. The null age effect is in line with previous studies using a FT-EEG approach for visual cognition in infancy, testing older infants over a large age-range (Rekow et al., 2024; Yan et al., 2024). This suggests that, from 2 months of age, the sensitivity to detect visual change is already reliable to synchronize with a rapid periodic change. The absence of face-sex modulation on this response was of paramount importance in our paradigm as it validates our approach of embedding faces of both sexes within the stimulation sequence to prevent different attentional levels related to the sequences’ content. In addition, it supports that the sequence reconstruction procedure had limited impact on the signal, as it preserved the fast frequency presentation, thereby indicating that lower frequency ranges should be similarly preserved. We can thus argue against attentional effects on the face-sex neural responses.

Our findings further revealed that the face-selective neural response underwent substantial development during the first months of life, independently of face-sex. Across all analyses, we measured a response in 2 month-old infants which was substantially larger at 5 months of age (up to three times the amplitude level in the longitudinal sample). We therefore reassess here the impressive ability of the young infant brain to tune to fast streams of stimuli and respond selectively to faces as opposed to the varied nonface items present each cycle of stimulation. While this contrasts with a recent FT-EEG study on category-selective activity from 3 months of age, which failed to evidence face-selective activity in their younger age groups despite a slower stimulation rate (Yan et al., 2024), it aligns with previous FT-EEG studies on generic (de Heering & Rossion, 2015; Kiseleva et al., 2024; Leleu et al., 2020; Rekow et al., 2024) or more fine-tuned face perception abilities including facelikeness, facial expression, or e.g., trustworthiness in infants of older age (Baccolo et al., 2023; Barry-Anwar et al., 2018; Peykarjou et al., 2022; Poncet et al., 2022; Rekow et al., 2021). In particular, together with the null result at the general visual response, we demonstrated that the age effect is specific to faces, thus the increase is not a mere visually-evoked activity, as can be captured by other EEG approaches (i.e., ERPs, see e.g., Di Lorenzo et al., 2020). More generally, it adds to the multimodal evidence for the developmental trajectory of category-selective activity (Deen et al., 2017; Kosakowski et al., 2022; O’Doherty et al., 2026; Spriet et al., 2022) and evidence of early structural brain development (Dubois et al., 2008; Gilmore et al., 2018; Zika et al., 2026).

Crucially, we found no evidence that face-selective neural responses differ according to viewing men or women’s faces. This does not support our main hypothesis of a differential neural processing between face-sex, inferred from the extensive behavioral literature. By contrast, our analyses favored a robust null effect, as no main effect or interaction were found from the full sequences, sex specific sequences, sex-distinctive sequences or extended samples, altogether supported by Bayesian statistics. This may appear surprising because neural measures can capture effects sometimes subtler than behavioral ones, and in this case, behavioral evidence had been consistent. The reviewed behavioral studies encompassed a large span of methods (spontaneous preference (e.g. Quinn et al., 2002), novelty preference (e.g. Leinbach & Fagot, 1993), or visual search (e.g. Rennels et al., 2017)), which might require a certain level of task engagement and be influenced by attention, motivation or stimulus familiarity, resulting in high attrition when this engagement is not met. Some studies suggested that the female bias was reinforced by a stronger social engagement with female individuals (starting with the primary caregiver) with the dynamic of the (potential) relationship taking over (Marquis & Sugden, 2019). Female adults seem to engage with infant’s more than male adults (K. Johnson et al., 2014) and infants were found to respond more to “motherese” than “fatherese” (Niwano & Sugai, 2003), the infant-directed speech produced by the respective parent, suggested to be explained by more extensive exposure to mother cues through in utero experience (Decasper & Prescott, 1984). By contrast, in our paradigm, only passive viewing was required, and as faces of both sexes randomly appeared within the same sequence, we captured an automatic (i.e., irrepressible) face categorization that might be less dependent on these various processes driving the behavioral preferences. Thus, it may indicate that those non perceptual components may better explain the behavioral differences in response to face-sex and that the behavioral female advantage may not originate from visual face-selective activity.

Alternatively, the stimuli variations across studies might further explain the differences in findings. The majority of the reviewed studies used entire face photographs (neck and hair visible but background removed, (Damon et al., 2023; Hillairet de Boisferon et al., 2014; S. P. Johnson et al., 2021; Righi et al., 2014), while others used more or less artificial (Kim et al., 2015; Rennels et al., 2016) greyscale or cropped versions (Fagan & Singer, 1979; Tham et al., 2015; Younger & Fearing, 1999), or even highly prototypical faces from fashion magazines (Leinbach & Fagot, 1993; Poulin-Dubois et al., 1994, 1998; Younger & Fearing, 1999), leading to potential confounds in attractiveness and prototypicality. Strikingly, the faces were systematically presented full-front. By contrast, we used natural color photographs with faces varying in size and viewpoints embedded in their original background. The stimulus set had demonstrated neural face-sex differences in an adult sample (Rekow & Röder, 2026), and each stimulus had been easily classified according to face-sex, with gender ratings confirming the perceived gender to fall on either half of the feminine vs masculine spectrum. The absence of face-sex effect in the current study might thus not stem from an absolute stimulus’ bias. We chose to rely on natural stimuli to evoke ecologically relevant face-sex differences. Admittedly, it may be that the available cues were not systematically detected by infants and did not match their prototypical face-sex cues. Previous report were made of nonfacial cues disrupting the female bias (Hillairet de Boisferon et al., 2014; Leinbach & Fagot, 1993), thus it is possible that the varied external cues present in the images contributed to an uneven neural classification according to face-sex in our sample. As the meta-analysis suggested only a relative small effect for the female bias (+2.3% altogether (Sugden & Marquis, 2017)), a sex-specific face-selective response may be relatively insensitive to these more specific cues, even if they influence behavioral preferences: with fewer viewpoint variations and longer presentation times, the gauging of sex-related cues might yield different outcomes. The absence of a neural modulation by sex distinctiveness further suggests that, at this age and at the level of face-selective periodic responses, neural sensitivity might primarily track the presence of a face rather than its position along a masculinity–femininity continuum. Future studies should investigate how and when face-sex neural responses begin to diverge over development, given that differences have been observed in adults using the same stimulus sets (Rekow & Röder, 2026).

Importantly, the absence of face-sex difference in our findings does not correspond to an absence of face-sex response overall. In fact, at both ages measured, a clear and significant response was found. This means that infants not only generalized across men and women’s faces in generic face perception, but that they also separately recognized each face-sex as a category and engaged a similar response towards faces of only women or only men. Together with an indistinguishable scalp activity, we thus suggest that when attentional components are removed, neural face-sex recognition activity might rely on a close neural circuitry. In sum, early face-selective sensitivity appears sufficiently responsive to support robust processing of faces of men or women, rather than being selectively tuned to the category that dominates infants’ everyday visual environment.

Finally, we could characterize the individual face exposure at each age tested in our sample. Overall, the findings are consistent with reports from head-mounted cameras and questionnaires, as we found that infants were more exposed to female individuals, starting from the primary caregivers. An increased number and frequency of interactions with individuals outside the parental dyad was found with age. This resonates with independent studies where an initial exposure dominated by a relatively small number of individuals is particularly concentrated on primary caregivers (most often mothers (Rennels & Davis, 2008; Sugden & Moulson, 2019), and later, the exposure to other individuals becomes more balanced (Jayaraman & Smith, 2019; Rennels & Davis, 2008). However, despite measurable individual differences in face-sex exposure, these differences did not predict neural responses to face-sex (or faces in general, see Table S6). This might appear surprising in particular for 5-months-old infants, as their accumulated experience with female faces (including their mother’s) would suggest a better female face processing (Ramsey et al., 2005). Other accounts implied that in this early age range, exposure might benefit specific faces, such as the caregiver’s face. In a study in 3.5 month-old infants, emotion perception was successfully achieved only on the parent’s faces (Montague & Walker– Andrews, 2002) and authors proposed that the more extensive time spent with the parents helped in more fine-grained discrimination for their own faces.

Despite good adoption and practicality of the in-lab questionnaire versions adapted from Rennels & Davis (2008), this approach comes with several limitations. First, we compromised on the precision of the report, as it relied on parent’s recall, and was often completed by only one parent. Second, despite no precise description of the 2^nd^ session’s purpose in advance, the 2^nd^ survey might have been biased by the first questionnaires by bringing to parent’s attention that their infant’s early face exposure could be meaningful. Nonetheless, the reported estimate approximated the literature consensus, thus we argue in favor of considering that these versions could become a useful tool for in-lab complementary measures.

To conclude, we present the first study to evaluate face-sex neural responses in infants younger than 6 months using an original design which prevents condition-differences in attention allocation. Early face-selective neural processing seems to be robust at 2 months of age and further strongly develops by 5 months. This development occurs similarly for female and male faces despite asymmetric everyday exposure. Previously reported behavioral asymmetries in face-sex processing may therefore arise from mechanisms that are not fully captured by face-selective neural responses alone, including differences in social engagement, familiarity, or the nature of infants’ interactions with female and male individuals. More broadly, the relation between everyday experience, behavioral preferences, and neural face processing does not appear to follow a simple linear tuning process of the same neural circuitry. Understanding how these processes become linked across development will require further investigation combining ecological measures of infants’ visual and social environments with complementary behavioral and neural indices along the protracted development of face perception.

## Supporting information

Supplementary informations

## Ethical statement

The research presented in this manuscript had been approved by the local ethics committee of the Faculty of Psychology and Human Movement Science (University on Hamburg) prior to data collection (#LEC_2023_036). The procedures followed were in accordance with the ethical standards of the Helsinki Declaration, which were developed by the World Medical Association.

## CRediT Roles

**Diane Rekow**: Conceptualization, Data Curation, Formal analysis, Funding Acquisition, Investigation, Project administration, Resources, Software, Visualization, Writing Original draft preparation and Review & Editing. **Duygu H. Bayir**: Investigation, Software, Writing Review & Editing. **Brigitte Röder**: Conceptualization, Funding Acquisition, Project administration, Resources, Writing Review & Editing.

## Acknowledgements

The authors are grateful to the families who took part in the study, and to Sophia Shearrer, Jakob Richter and Dagmar Toedter for their assistance in recruitment and data collection.

## Data availability

The preprocessed EEG data, extracted EEG data and raw questionnaire outputs necessary to reproduce the analyses presented here are publicly accessible on the following repository [http://doi.org/10.25592/uhhfdm.22303 made available at publication stage]. The R scripts written to reproduce the analyses are available from the corresponding author upon request. The materials necessary to attempt to replicate the findings are available from the corresponding author upon request. The analyses presented here were not preregistered.

