## Supplementary informations for "Face perception develops in parallel for male and female faces during early infancy: A longitudinal frequency-tagging electroencephalographic study"

bioRvis preprint version

---

**Table S1:**

*Face exposure questionnaire in German and English*

Note: German version of the face exposure questionnaire (original language used with the parents)

#### Exposition gegenüber männlichen und weiblichen Gesichtern

*Wir würden Ihnen gerne ein paar kurze Fragen zu Ihren Interaktionen mit Ihrem Kind stellen, um mehr Informationen über die Exposition gegenüber männlichen und weiblichen Gesichtern zu erhalten (bekannt und unbekannt).*

*Bitte antworten Sie so spontan wie möglich, die erste Antwort ist oft die beste Schätzung.*

| **Im letzten Monat: Wie oft hat Ihr Kind im Durchschnitt pro Woche mit einem anderen Erwachsenen interagiert (weniger als 1 m Abstand, länger als 5 Minuten)?** | | | | |
| --- | --- | --- | --- | --- |
| | 0 | 1-5 | 6-15 | 15+ |
| Wie oft mit einer Frau | | | | |
| Insgesamt mit wie vielen verschiedenen Frauen | | | | |
| Wie oft mit einem Mann | | | | |
| Insgesamt mit wie vielen verschiedenen Männern | | | | |

| **Regelmäßig (allwöchentlich) ist Ihr Kind außer Ihnen im Kontakt mit Kinderbetreuer?** | | | | |
| --- | --- | --- | --- | --- |
| | Männer | Frauen | Beide | Kein |
| Großeltern | | | | |
| Kitas | | | | |
| Nanny/Tagesmutter/Au Pair | | | | |
| Andere Erwachsene (z.B. Freunde) | | | | |

| **Wenn Sie auf die letzte Frage positiv geantw ortet haben, beschreiben Sie bitte ab welchem Alter Ihres Kindes der regelmäßige Kontakt besteht für jeden Fall, z.B. geht in die Kita seit dem Alter von 3 Monaten.** |
| --- |

#### Bekannte Gesichter

Könnten Sie schätzen, wie oft Sie in der letzten Woche im Durchschnitt pro Tag mit Ihrem Kind:

• eine oberflächliche Interaktion (mehr als 2 m entfernt, die Interaktion dauert weniger als 10 Sekunden, das Kind nimmt keinen Blickkontakt auf) hatten z.B. Sie sind in dem gleichen Raum und sehen einander.

• eine kurze Interaktion (zwischen 1 und 2 m entfernt, die Interaktion dauert zwischen 10 Sekunden und 1 Minute, der Säugling nimmt gelegentlich Blickkontakt auf) hatten z.B. Sie sind zusammen mit Ihrem Kind und einer anderen Person und interagieren abwechselnd mit Ihrem Kind und der anderen Person.

• eine mäßige Interaktion (zwischen 60cm-1m entfernt, Interaktion dauert 1-5min, Blickkontakt mindestens die Hälfte der Zeit) hatten z.B. während Sie die Windeln wechseln oder Ihr Kind füttern.

• eine starke Interaktion (weniger als 60 cm Abstand, Interaktion von 5 Minuten oder mehr, Blickkontakt die meiste Zeit) hatten z.B. wenn Sie mit ihrem Kind spielen oder kuscheln.

**FÜR DIE MUTTER**

| **Könnten Sie schätzen, wie oft Sie in der letzten Woche im Durchschnitt pro Tag mit Ihrem Kind:** | | | | |
| --- | --- | --- | --- | --- |
| | 0-5 | 6-10 | 10-20 | 20+ |
| oberflächliche Interaktion | | | | |
| kurze Interaktion | | | | |
| mäßige Interaktion | | | | |
| starke Interaktion | | | | |

| **Hat Sich dies seit dem letzten Monat geändert?** | | | |
| --- | --- | --- | --- |
| | mehr | gleich | weniger |
| oberflächliche Interaktion | | | |
| kurze Interaktion | | | |
| mäßige Interaktion | | | |
| starke Interaktion | | | |

**FÜR DEN VATER**

| **Könnten Sie schätzen, wie oft Sie in der letzten Woche im Durchschnitt pro Tag mit Ihrem Kind:** | | | | |
| --- | --- | --- | --- | --- |
| | 0-5 | 6-10 | 10-20 | 20+ |
| oberflächliche Interaktion | | | | |
| kurze Interaktion | | | | |
| mäßige Interaktion | | | | |
| starke Interaktion | | | | |

| **Hat Sich dies seit dem letzten Monat geändert?** | | | |
| --- | --- | --- | --- |
| | mehr | gleich | weniger |
| oberflächliche Interaktion | | | |
| kurze Interaktion | | | |
| mäßige Interaktion | | | |
| starke Interaktion | | | |

| **Wer hat den Fragenbogen ausgefüllt?** |
| --- |
| die Mütter |
| der Vater |
| beide |

| **Haben Sie Bemerkungen?** |
| --- |

Note: English translation for the current manuscript.

#### Exposure to male and female faces

*We would like to ask you a few brief questions about your interactions with your child to gather more information about their exposure to male and female faces (both familiar and unfamiliar).*
*Please answer as spontaneously as possible; the first answer is often the best estimate.*

| **Last month: On average, how often per week did your child interact with another adult (at a distance of less than 1 m, for more than 5 minutes)?** | | | | |
| --- | --- | --- | --- | --- |
| | 0 | 1-5 | 6-15 | 15+ |
| How often with a woman? | | | | |
| In total, with how many women? | | | | |
| How often with a man? | | | | |
| In total, with how many men? | | | | |

| **Is your child in regular (weekly) contact with childcare providers other than you?** | | | | |
| --- | --- | --- | --- | --- |
| | Men | Women | Both | None |
| Grand-parents | | | | |
| Daycare | | | | |
| Nanny/Babysitter/Au Pair | | | | |
| Other adults (e.g., friends) | | | | |

| **If you answered “yes” to the last question, please describe at what age your child began having regular contact in each case; for example, “has been attending daycare since the age of 3 months.”** |
| --- |

#### Familiar faces

Could you estimate how often, on average, you spent time with your child each day over the past week:

• A fleeting involvement (more than 2 meters apart, lasting less than 10 seconds, with the child not making eye contact), for example, you are in the same room and can see each other.

• A brief involvement (at a distance of between 1 and 2 meters, lasting between 10 seconds and 1 minute, during which the infant occasionally makes eye contact), for example, you are with your child and another person, and you take turns interacting with your child and the other person.

• A moderate involvement (at a distance of 60 cm to 1 m, lasting 1–5 minutes, with eye contact for at least half the time), for example, while changing diapers or feeding your child.

• A high involvement (less than 60 cm apart, interaction lasting 5 minutes or more, eye contact most of the time), such as when you play with or cuddle your child.

**For the mother**

| **Could you estimate how often, on average, you spent time with your child each day over the past week:** | | | | |
| --- | --- | --- | --- | --- |
| | 0-5 | 6-10 | 10-20 | 20+ |
| Fleeting involvement | | | | |
| Brief involvement | | | | |
| Moderate involvement | | | | |
| High involvement | | | | |

| **How did this evolve over the past month?** | | | |
| --- | --- | --- | --- |
| | more | same | less |
| Fleeting involvement | | | |
| Brief involvement | | | |
| Moderate involvement | | | |
| High involvement | | | |

**For the father**

| **Could you estimate how often, on average, you spent time with your child each day over the past week:** | | | | |
| --- | --- | --- | --- | --- |
| | 0-5 | 6-10 | 10-20 | 20+ |
| Fleeting involvement | | | | |
| Brief involvement | | | | |
| Moderate involvement | | | | |
| High involvement | | | | |

| **How did this evolve over the past month?** | | | |
| --- | --- | --- | --- |
| | more | same | less |
| Fleeting involvement | | | |
| Brief involvement | | | |
| Moderate involvement | | | |
| High involvement | | | |

| **Who filled the questionnaire?** |
| --- |
| The mother |
| The father |
| Both |

| **Do you have remarks?** |
| --- |

**Table S2.**

*Synthesis of the different models used for frequentist and Bayesian analyses on the longitudinal sample.*

| ***Analysis*** | ***Response*** | ***Models*** |
| --- | --- | --- |
| ***Full sequence*** | ***6 Hz*** | LMM: Amplitude ~ Age + (1 \| Participant)<br>Bayes: Amplitude ~ Age + Participant |
| | ***1 Hz*** | LMM: Amplitude ~ Age * ROI + (1 \| Participant)<br>Bayes: Amplitude ~ Age * ROI + Participant |
| ***Face-sex*** | ***6 Hz*** | LMM: Amplitude ~ Age * FaceSex + (1 \| Participant)<br>Bayes: Amplitude ~ Age * FaceSex + Participant |
| | ***1 Hz*** | LMM: Amplitude ~ Age * FaceSex * ROI + (1 \| Participant)<br>Bayes: Amplitude ~ Age * FaceSex * ROI + Participant |
| ***Face exposure*** | ***Parents*** | LMM: Time ~ Age * Parent + (1 \| Participant)<br>Bayes: Time ~ Age * Parent + Participant |
| | ***N Familiar*** | LMM: N ~ Age * Familiar + (1 \| Participant)<br>Bayes: N ~ Age * Familiar + Participant |
| | ***N Stranger*** | LMM: N ~ Age * Stranger + (1 \| Participant)<br>Bayes: N ~ Age * Stranger + Participant |
| | ***Frequency stranger*** | LMM: Frequency ~ Age * Stranger + (1 \| Participant)<br>Bayes: Frequency ~ Age * Stranger + Participant |
| ***Sex distinctiveness*** | ***6 Hz*** | LMM: Amplitude ~ Age * FaceSex * Distinctiveness + (1 \| Participant)<br>Bayes: Amplitude ~ Age * FaceSex * Distinctiveness + Participant |
| | ***1 Hz*** | LMM: Amplitude ~ Age * FaceSex * Distinctiveness + (1 \| Participant)<br>Bayes: Amplitude ~ Age * FaceSex * Distinctiveness + Participant |

**Table S3.**

*Summary of the frequentist and Bayesian models performed for the full sample analyses ($N = 91$).*

| ***Analysis*** | ***Response*** | ***Statistical model*** |
| --- | --- | --- |
| **Full sequence** | **6 Hz** | Amplitude ~ Sample * Age + (1 \| Participant)<br>Bayes: Amplitude ~ Sample * Age + Participant |
| **Face-sex** | **6 Hz** | Amplitude ~ Sample * Age * FaceSex + (1 \| Participant)<br>Bayes: Amplitude ~ Sample * Age * FaceSex + Participant |
| **Full sequence** | **1 Hz** | Amplitude ~ Sample * Age * FaceSex * ROI + (1 \| Participant)<br>Bayes: Amplitude ~ Sample * Age + Participant |
| **Face-sex** | **1 Hz** | Amplitude ~ Sample * Age * FaceSex * ROI + (1 \| Participant)<br>Bayes: Amplitude ~ Sample * Age * FaceSex * ROI + Participant |

**Table S4.**

*Group and individual Z-scores obtained for each frequency, age group and ROI in the full sequence analysis (Longitudinal sample, N = 30).*

| | | | ***Face-selectivity*** | |
|---|---|---|---|---|
| | ***Age*** | ***ROI*** | ***Group Z-score*** | ***% individual*** |
| **1 Hz** | **2** | avg | 3.48 | 33.3% |
| | | lOT | 1.88 | 30.0% |
| | | mO | 2.22 | 26.7% |
| | | rOT | 2.73 | 23.3% |
| | **5** | avg | 10.31 | 60.0% |
| | | lOT | 7.77 | 40.0% |
| | | mO | 10.93 | 36.7% |
| | | rOT | 5.31 | 43.3% |
| **6 Hz** | **2** | mO | 124.81 | 90.0% |
| | **5** | mO | 70.20 | 100.0% |

Note. The “avg” ROI represent the average of lOT, mO and rOT. All Z-scores were significant ($Z > 1.64$, $p > .05$). Proportions of individuals reaching significance for each ROI, response and conditions are given in percentage.

**Table S5.**

*Group and individual Z-scores obtained for each frequency, age group and ROI in the face-sex analysis (response to women or men’s faces) from the Longitudinal sample (N = 30).*

| | | | ***Women's face*** | | ***Men's face*** | |
|---|---|---|---|---|---|---|
| | ***Age*** | ***ROI*** | ***Group Z-score*** | ***% individual*** | ***Group Z-score*** | ***% individual*** |
| **1 Hz** | **2** | avg | **3.81** | 13.3% | *1.60* | 23.3% |
| | | lOT | **2.17** | 20.0% | *1.32* | 13.3% |
| | | mO | *0.41* | 16.7% | **2.08** | 26.7% |
| | | rOT | *1.12* | 16.7% | *0.85* | 20.0% |
| | **5** | avg | **5.26** | 26.7% | **7.16** | 46.7% |
| | | lOT | **2.85** | 30.0% | **5.63** | 43.3% |
| | | mO | **6.36** | 26.7% | **6.52** | 30.0% |
| | | rOT | **3.32** | 23.3% | **1.94** | 30.0% |
| **6 Hz** | **2** | mO | **175.87** | 93.3% | **69.42** | 90.0% |
| | **5** | mO | **40.07** | 86.7% | **77.39** | 93.3% |

Note. The “avg” ROI represent the average of lOT, mO and rOT. Significant Z-scores are highlighted in bold and grey. Proportions of individuals reaching significance for each ROI, response and conditions are given in percentage.

### Supplementary Results I:

#### Face exposure and neural sensitivity

At 6 Hz, the correlation was neither significant at 2 months ($r(25) = .27$, $p = .17$), nor at 5 months ($r(28) = .12$, $p = .52$, Figure S1A). Similarly, at 1 Hz, no significant correlation was observed at 2 months, ($r(25) = .23$, $p = .25$), nor at 5 months, ($r(28) = .01$, $p = .96$, Figure S1B). Combining the age groups did not change the output of the correlations.

**Figure S1.**

*Exploration of a relation between face exposure and neural sensitivity.*

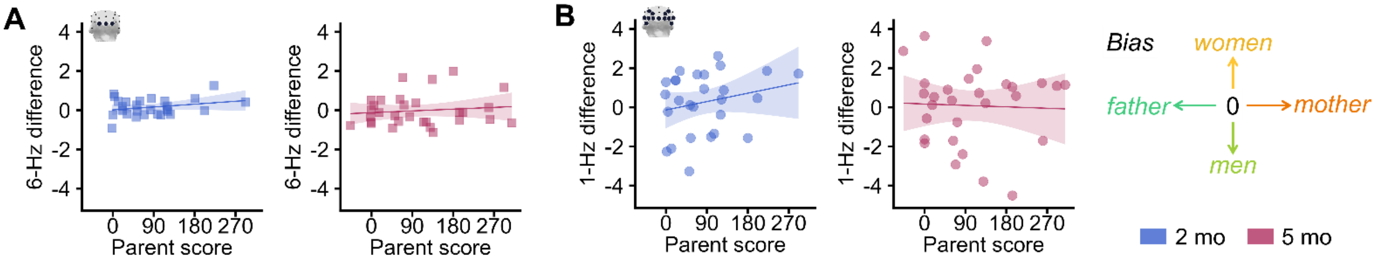

Note. Pearson correlations for the Parent score as a function of the amplitude difference at 1 Hz (**A**) and 6 Hz (**B**), between sequences with women or men’s faces, at 2 months (blue) and 5 months of age (maroon). Individual data is represented by squares (6-Hz) or dots (1-Hz), the colored ribbon represent the SEM. A positive parent score represents a bias towards maternal exposure, a positive amplitude difference represents an advantage in the sequences with women’s faces, as illustrated by the schema on the right panel.

**Table S6.**

*Pearson correlations between Parent score and the face-selective amplitude (full sequences, both face-sexes) over the average ROIs.*

| | | ***6 Hz*** | | | ***1 Hz*** | | |
|---|---|---|---|---|---|---|---|
| | ***N*** | ***r*** | ***t*** | ***p*** | ***r*** | ***t*** | ***p*** |
| ***2 months*** | 27 | -.22 | -1.15 | .26 | -.25 | -1.30 | .21 |
| ***5 months*** | 30 | .05 | 0.26 | .79 | -.29 | -1.61 | .12 |

Note. Outcomes are reported with Pearson r, t test value and p-value for each age and visual response. The analysis was performed on the longitudinal sample ($N = 30$, 3 missing data at 2 months).

### Supplementary Results II:

#### Sex distinctiveness

We tested whether neural responses were modulated by face distinctiveness (low vs. high rated femininity or masculinity). In the case of the 6-Hz general visual response, the LMM revealed no significant main effect of Distinctiveness, $F(1, 203) = 0.41$, $p = .52$, and Bayesian analyses provided moderate evidence in favor of the null hypothesis ($BF_{01} = 5.69$). No interactions involving Distinctiveness were observed (all $Fs < 0.41$, $ps \geq .52$), with Bayesian analyses also providing moderate evidence for the absence of corresponding interactions ($BF_{01}$ range: 3.4–4.8). Consistent with the main analyses, no main effect of Face-sex or Age × Face-sex interaction were observed ($F < 0.09$, $p > .77$, Figure S2A).

For the 1-Hz response, the LMM revealed no significant main effects of Age, Face-sex, ROI, or Distinctiveness (all $ps \geq .14$), and none of the interactions reached significance (all $ps \geq .16$, Figure S2B). Bayesian analyses provided evidence for excluding these effects from the model, including Age (moderate: $BF_{01} = 4.46$), Distinctiveness (strong: $BF_{01} = 13.44$), ROI (strong: $BF_{01} = 17.65$), and the Age × Face-sex interaction (moderate: $BF_{01} = 7.29$). However, the evidence regarding the main effect of Face-sex was this time found inconclusive ($BF_{01} = 0.79$).

**Figure S2.**

*Exploration of the effect of sex distinctiveness on the face-sex selective response.*

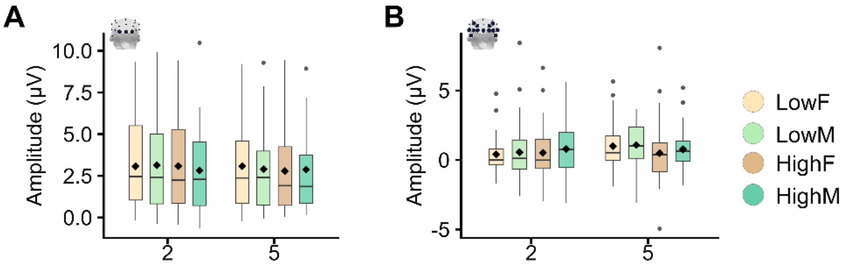

Note. Boxplots of the summed amplitude response for (**A**) the 6-Hz general visual response and (**B**) the 1-Hz face-sex-selective response as a function of age and sex distinctiveness. Within each boxplot, the vertical line represents the median value and the black diamond the arithmetic mean.
